# Timing determines whether subthalamic stimulation is disease-modifying in a synucleinopathy rat model of Parkinson’s disease

**DOI:** 10.64898/2026.12.02.770918

**Authors:** Chi Wang Ip, Syeda Madiha, Katarina Hofman, Dennis Klein, Jiazhi Chen, Wei Chen, Rhonda McFleder, Susanne Knorr, James Koprich, Jonathan Brotchie, Jens Volkmann

**Author notes:** Corresponding authors: Prof. Dr. Chi Wang Ip, Prof. Dr. med. Jens Volkmann.

## Abstract

Subthalamic nucleus deep brain stimulation (STN-DBS) is an established therapy for Parkinson’s disease, but whether it can modify the underlying neurodegenerative process remains unresolved. Using a delayed-start design in a progressive AAV1/2-A53T α-synuclein rat model, we tested whether the timing of STN-DBS determines its capacity to alter disease course. Early and late stimulation improved motor performance and reaching kinematics compared with sham stimulation during active treatment, demonstrating symptomatic efficacy at both intervention stages. However, only early STN-DBS-initiated before overt motor deficits emerged-produced behavioral recovery that persisted after a 29-day washout. In addition, early stimulation preserved nigral dopaminergic neurons and striatal terminals, restored dopamine homeostasis, reduced α-synuclein pathology, and increased autophagy-associated marker expression, whereas late stimulation failed to protect the nigrostriatal system. This sustained early-treatment advantage, despite equivalent cumulative stimulation, satisfies criteria for disease modification. Our findings define a critical therapeutic window for DBS and support early circuit-based intervention as a disease-modifying strategy in synucleinopathy.

## Introduction

Parkinson’s disease (PD) is the second most prevalent neurodegenerative disorder worldwide, characterized by progressive loss of dopaminergic neurons in the substantia nigra pars compacta (SNpc), accumulation of α-synuclein pathology, and consequent motor and non-motor disability^1^. Despite substantial advances in symptomatic therapies, no currently available treatment slows or halts the underlying neurodegenerative process, leaving disease modification as a central unmet need in PD therapeutics^2^.

Among available interventions, subthalamic nucleus deep brain stimulation (STN-DBS) is the most effective treatment for motor fluctuations and dyskinesias in advanced PD^3^. Its therapeutic effects are attributed to normalization of pathological oscillatory activity within the basal ganglia–thalamo-cortical circuit^4^. Beyond these circuit-level effects, converging indirect evidence suggests that DBS may influence disease progression: long-term clinical cohorts have documented sustained motor benefit and delayed disability milestones in DBS-treated patients^5,6^, and preclinical studies in toxin-based models have suggested neuroprotective effects^7,8^. However, these models rely on acute lesions and do not recapitulate progressive α-synuclein pathology, limiting their relevance for evaluating disease modification in PD pathobiology^9^.

We previously demonstrated that STN-DBS is neuroprotective in the unilateral AAV1/2-A53T α-synuclein rat model, which reproduces progressive nigrostriatal degeneration and Lewy-like aggregation more faithfully than toxin-based approaches^10^. A critical unresolved question-central to translating such findings into clinical trial design-is whether the capacity of DBS to engage neuroprotective mechanisms depends on the timing of intervention relative to disease progression.

Delayed-start designs provide a conceptual framework to distinguish symptomatic from disease-modifying effects. In this framework, transient improvements reflect symptomatic action, whereas persistent benefit after delayed treatment or washout indicates a sustained alteration of disease trajectory rather than masking of symptoms^11^. Applying this logic to preclinical models enables direct testing of whether DBS modifies the underlying neurodegenerative process.

Here, we implemented a delayed-start paradigm in the AAV1/2-A53T α-synuclein model, comparing STN-DBS initiated before the emergence of motor deficits (early) with stimulation initiated after stable behavioral impairment had developed (late). Using behavioral, kinematic, neurochemical, and histological endpoints assessed during stimulation and after washout, we tested whether DBS alters the trajectory of synucleinopathy-driven degeneration. Our findings reveal a pronounced timing dependence: early STN-DBS confers durable neuroprotection and fulfills criteria for disease modification, whereas late stimulation-despite robust symptomatic efficacy-fails to preserve the nigrostriatal substrate.

## Results

### Early, but not late, STN-DBS produces durable rescue of skilled forelimb behavior

We first assessed whether the timing of STN-DBS onset influenced the durability of motor recovery by longitudinally measuring skilled forelimb performance in the single-pellet reaching task (SPRT), with success rates expressed relative to each animal’s pre-injection baseline (Fig. 1, 2a). In the late-start cohort (stimulation onset 5 weeks post-injection), AAV1/2-A53T injection induced a robust motor deficit prior to stimulation compared with EV controls (Extended Data Fig. 1a). Following 21 days of STN-DBS, late-stimulated animals improved, but remained below EV controls and declined non-significantly after 24h washout (Fig. 2a, b; Extended Data Fig. 1b, c), indicating a predominantly symptomatic effect. In the early-start cohort (stimulation onset on day 7), no differences were present compared to baseline (Extended Data Fig. 1d). Following stimulation, performance normalized remained stable after 24-hour washout, and persisted after 29-day washout(Fig. 2a, b; Extended Data Fig. 1e-g). Together, these findings indicate that early, but not late, STN-DBS produces sustained recovery of skilled forelimb performance, consistent with a disease-modifying effect of early intervention.

**Figure 1.**
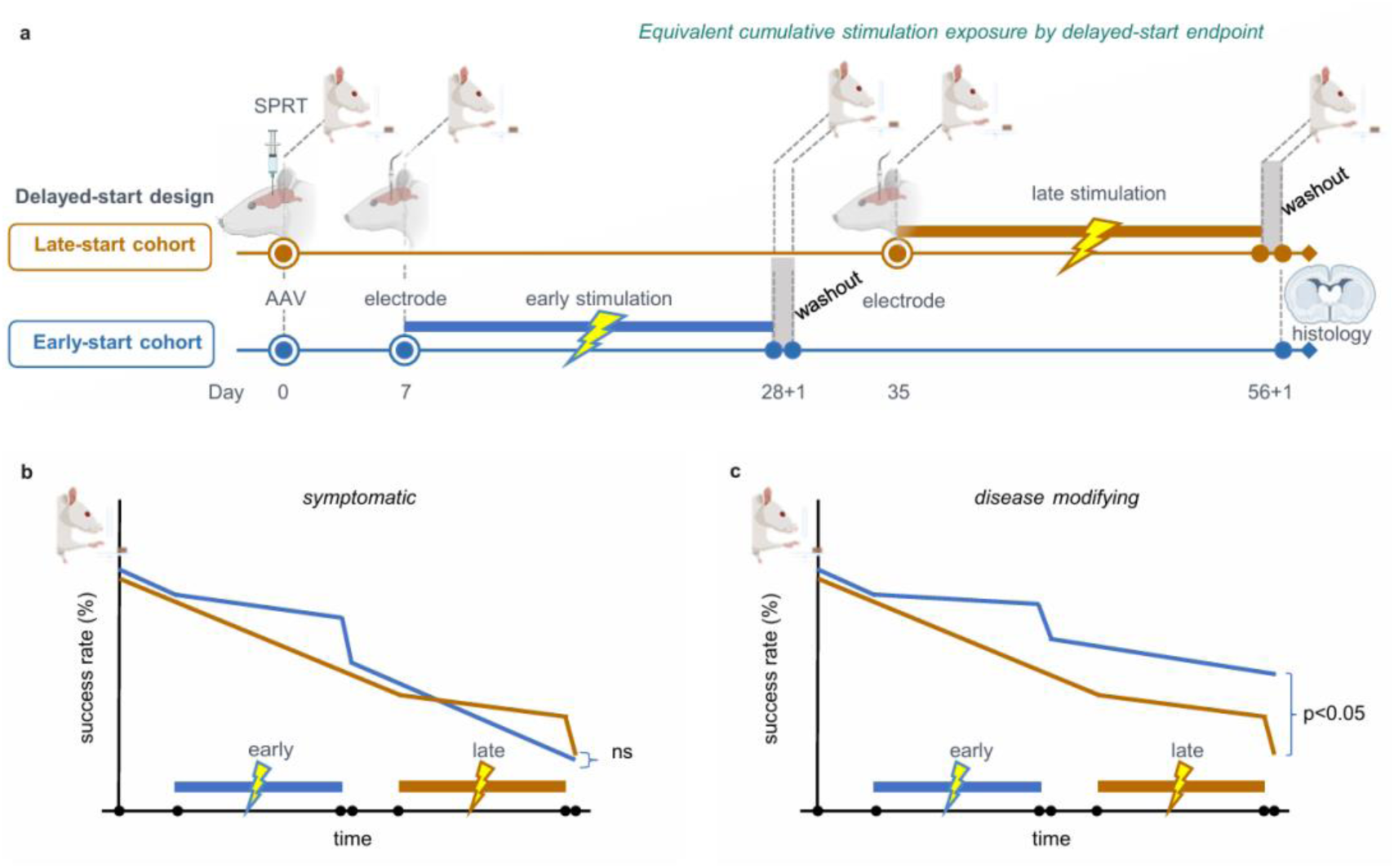
Schematic delayed-start design for distinguishing symptomatic from disease-modifying effects. **a** Early– and late-start cohorts receive identical cumulative STN-DBS exposure at different stages after AAV-A53T injection and are evaluated after washout at a common endpoint. **b** Expected pattern for a purely symptomatic intervention: benefit during stimulation, with early– and late-start trajectories converging after washout. (c) Expected pattern for a disease-modifying intervention: the early-treatment advantage persists after washout despite equivalent cumulative stimulation exposure. Schematic only; no additional experimental data are represented.

**Figure 2.**
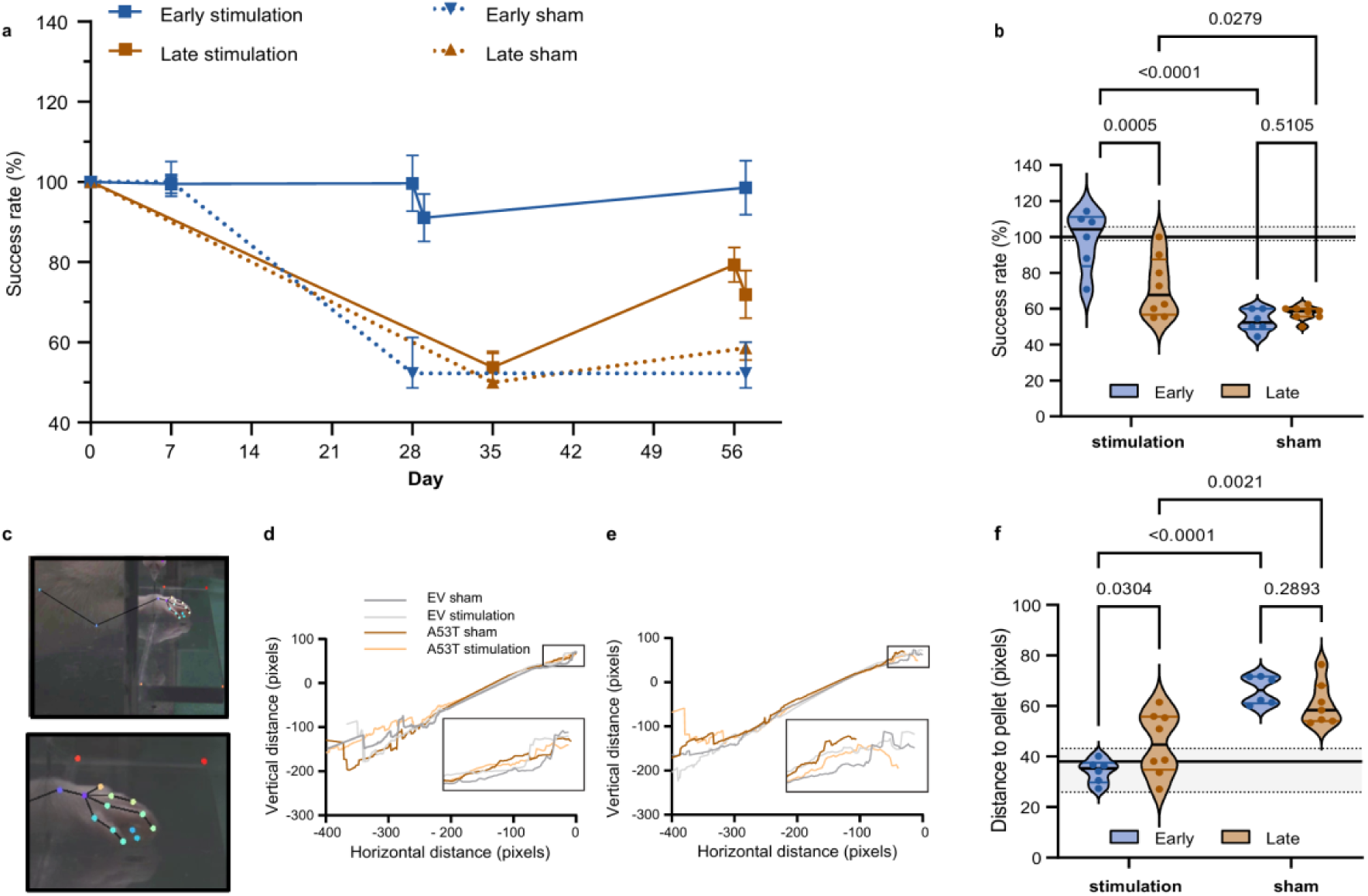
Early STN-DBS produces durable motor rescue and preserves reaching kinematics. **a** Longitudinal single-pellet reaching task (SPRT) success rate in early– and late-start A53T groups across the experimental timeline. **b** Matched endpoint comparison of SPRT performance in early and late sham and STN-DBS A53T rats (stimulation: *F*(1,23) = 49.33, *P* < 0.0001; timing: *F*(1,23) = 5.691, *P* = 0.0257; interaction: *F*(1,23) = 0.6872, *P* = 0.4156) **c**Representative DeepLabCut tracking frames of annotated body parts, the pellet and the chamber (below at higher magnification). **d**, **e** Representative averaged reaching trajectories at baseline (**d**) and at week 8 (**e**) in late-start A53T and EV groups illustrating forelimb kinematics and distance to pellet (magnified in inset). **f** Horizontal endpoint distance from the forepaw to the pellet in early and late sham and STN-DBS A53T rats (stimulation: *F*(1,24) = 40.62, *P* < 0.0001; timing: *F*(1,24) = 5.586, *P* = 0.0265; interaction: *F*(1,24) = 10.94, *P* = 0.0030). Statistical comparisons were performed using two-way ANOVA followed by uncorrected Fisher’s least significant difference (LSD) multiple-comparisons tests (**b**, **f**). Each circle represents the mean value of one rat; n = 6-8 animals per group. Exact *P* values are indicated in the graphs. The median and 95% confidence interval of the pooled EV sham groups are shown as reference (gray) and were not included in statistical comparisons. Data are presented as violin plots showing individual values, median and interquartile range.

### Early STN-DBS preserves kinematic precision of reaching movements

We next investigated whether this persistent behavioral improvement was accompanied by normalization of limb kinematics rather than reflecting a compensatory movement strategy. To address this, we tracked forelimb reaching trajectories using DeepLabCut and quantified the horizontal endpoint distance between the forepaw and the pellet as a measure of kinematic precision (Fig. 2c – e). Late STN-DBS significantly improved endpoint accuracy compared with sham stimulation but did not normalize reaching trajectories (Fig. 2e, f; Extended Data Fig. 2a-d). Early STN-DBS restored endpoint accuracy and maintained this improvement even after 29 days of washout (Fig. 2f; Extended Data Fig. 2d-h); Together, these findings indicate that early STN-DBS achieves more complete and durable normalization of reaching kinematics than late stimulation, suggesting that early intervention preserves the underlying neural substrate rather than merely enabling compensatory strategies.

### Only early STN-DBS preserves nigrostriatal neurons and terminals

Having established that early STN-DBS produces durable behavioral recovery, we next investigated whether these benefits were accompanied by preservation of the nigrostriatal substrate. Therefore, we quantified TH^+^ dopaminergic and Nissl^+^ absolute neuron numbers in the SNpc using unbiased stereology and assessed striatal TH^+^fiber density by optical densitometry (Fig. 3). Late STN-DBS did not significantly preserve either TH⁺ or Nissl⁺ neurons compared with late sham stimulation (Fig. 3a-c). By contrast, early STN-DBS preserved both neuronal populations relative to early sham-stimulated controls, with significantly greater neuronal numbers than those observed following late stimulation (Fig. 3a–c). Striatal dopaminergic terminal density was likewise preserved by early, but not late, stimulation (Fig. 3d, e). Together, these findings indicate that the neuroprotective effects of STN-DBS depend on the timing of intervention, with early stimulation preserving both nigral dopaminergic cell bodies and their striatal projections.

**Figure 3.**
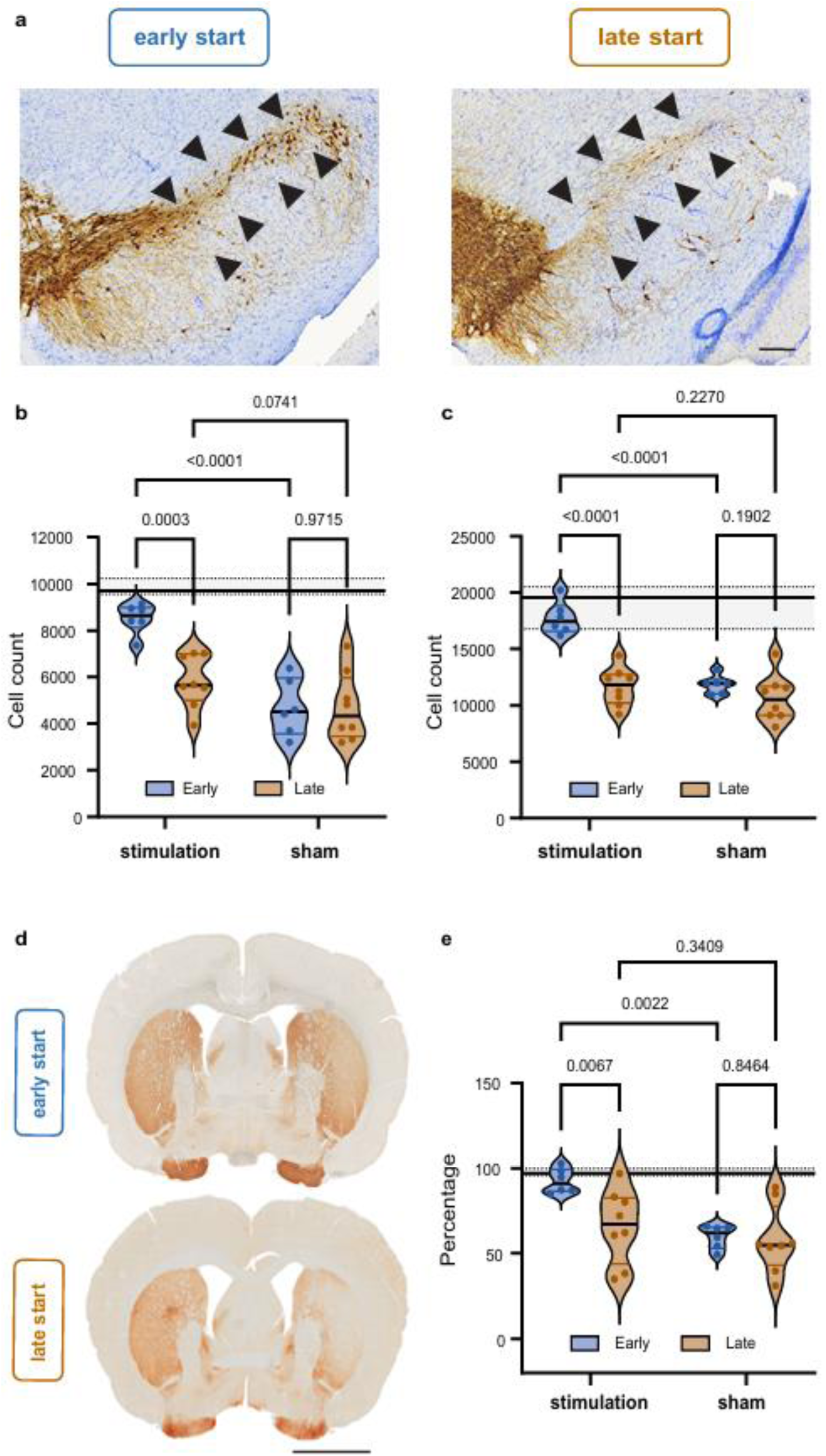
Early STN-DBS preserves nigrostriatal integrity. **a** Representative tyrosine hydroxylase (TH)-immunostained sections of the substantia nigra pars compacta (SNpc) from early and late STN-DBS A53T rats. **b** Unbiased stereological quantification of TH^+^ neurons in the SNpc (stimulation: *F*(1,24) = 30.02, *P* < 0.0001; timing: *F*(1,24) = 8.898, *P* = 0.0065; interaction: *F*(1,24) = 9.205, *P* = 0.0057). **c** Unbiased stereological quantification of Nissl^+^ neurons in the SNpc (stimulation: *F*(1,24) = 30.90, *P* < 0.0001; timing: *F*(1,24) = 34.13, *P* < 0.0001; interaction: *F*(1,24) = 15.49, *P* = 0.0006). **d** Representative TH immunoreactivity in the striatum from early and late STN-DBS A53T rats. **e** Quantification of striatal TH+ fiber density (stimulation: *F*(1,24) = 10.45, *P* = 0.0035; timing: *F*(1,24) = 5.007, *P* = 0.0348; interaction: *F*(1,24) = 3.844, *P* = 0.0616). Statistical comparisons were performed using two-way ANOVA followed by uncorrected Fisher’s LSD multiple-comparisons tests. Each circle represents the mean value of one rat; n = 6-8 animals per group. Exact *P* values are indicated in the graphs. The median and 95% confidence interval of the pooled EV sham groups are shown as reference (gray) and were not included in statistical comparisons. Data are presented as violin plots showing individual values, median and interquartile range. Scale bars, a = 200µm, d = 2000µm.

### Early STN-DBS preserves dopamine homeostasis

Because dopaminergic neurotransmission depends not only on neuronal survival and terminal integrity but also on dopamine synthesis and metabolism, we next investigated whether early STN-DBS also preserved striatal dopamine homeostasis. For this, we quantified striatal dopamine (DA) content and its metabolite homovanillic acid (HVA) by HPLC, with both measures expressed relative to the non-injected hemisphere. The HVA/DA ratio was used as an index of dopamine turnover. Late STN-DBS failed to restore striatal dopamine levels or turnover relative to sham-stimulated A53T animals (Fig. 4a, b). In contrast, early STN-DBS preserved striatal dopamine content and HVA/DA turnover (Fig. 4a, b). Together, these findings indicate that early, but not late, STN-DBS preserves dopamine homeostasis in the nigrostriatal system.

**Figure 4.**
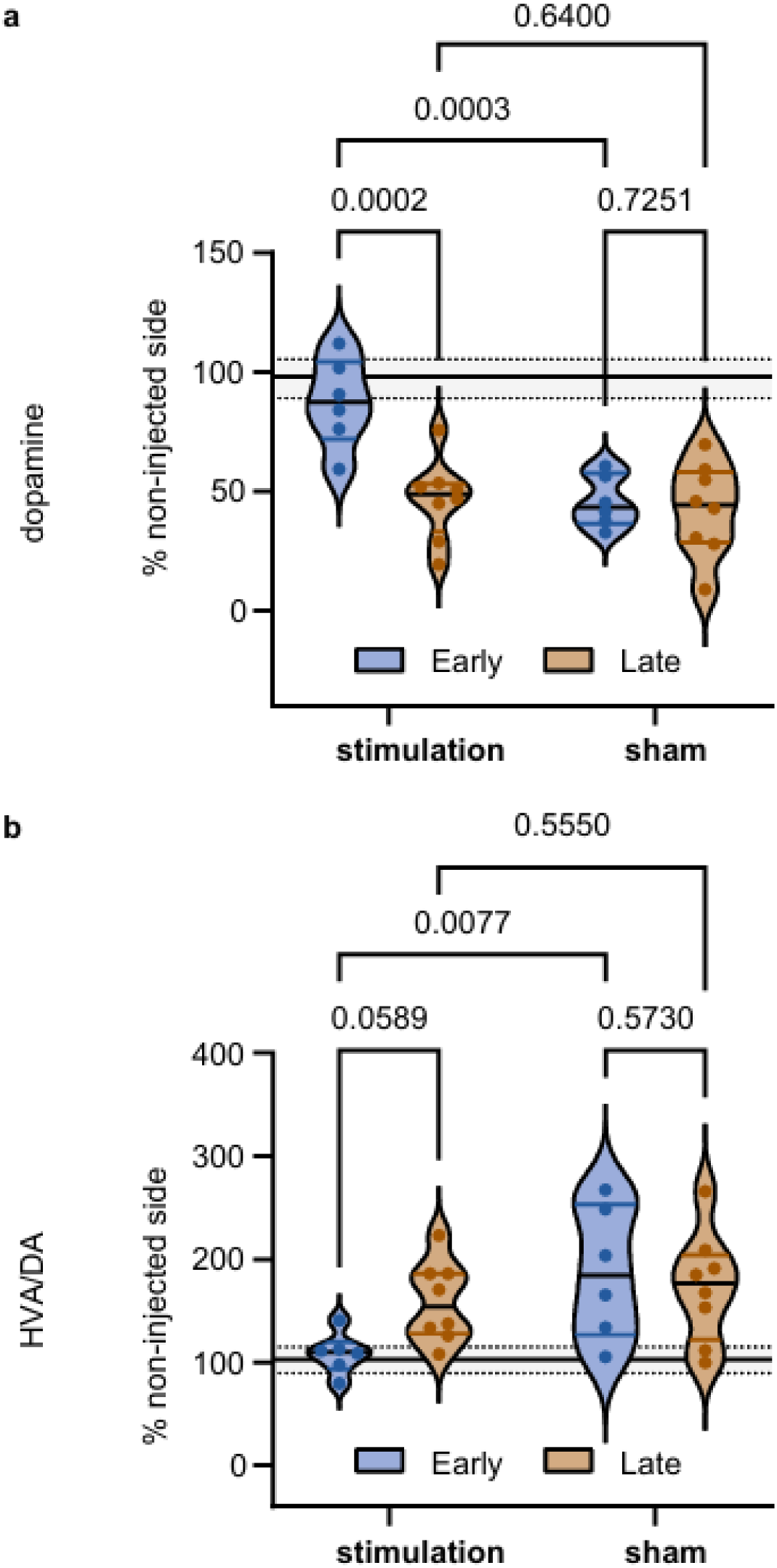
Early STN-DBS restores striatal dopamine homeostasis. **a** Striatal dopamine levels in stimulated and sham-stimulated early– and late-start A53T animals, expressed relative to the non-injected hemisphere (stimulation: *F*(1,24) = 12.16, *P* = 0.0018; timing: *F*(1,24) = 11.45, *P* = 0.0025; interaction: *F*(1,24) = 8.298, *P* = 0.0082). **b** HVA/DA ratios as an index of dopamine turnover in the corresponding groups (stimulation: *F*(1,24) = 6.709, *P* = 0.0161; timing: *F*(1,24) = 0.9960, *P* = 0.3282; interaction: *F*(1,24) = 3.262, *P* = 0.0834).Statistical comparisons were performed using two-way ANOVA followed by uncorrected Fisher’s LSD multiple-comparisons tests. n = 6-8 animals per group. Exact *P* values are indicated in the graphs. The median and 95% confidence interval of the pooled EV sham groups are shown as reference (gray) and were not included in statistical comparisons. Data are presented as violin plots showing individual values, median and interquartile range.

### Early STN-DBS differentially affects α-synuclein expression and aggregation

We next asked whether the structural and neurochemical preservation of the nigrostriatal system with early STN-DBS was accompanied by changes in α-synuclein pathology, which is thought to drive neurodegeneration in this model. To distinguish effects on overall α-synuclein expression from those on the accumulation of proteinase K-resistant pathological species, we quantified total and proteinase K-resistant α-synuclein in the nigrostriatal system (Fig. 5). Total α-synuclein immunoreactivity, reflecting AAV-driven A53T expression, did not differ significantly between STN-DBS and sham animals in either the early– or late-start cohorts (Fig. 5a, b), indicating that STN-DBS did not alter viral transduction efficiency or transgene expression, providing a critical control for the interpretation of downstream effects on pathology.

**Figure 5.**
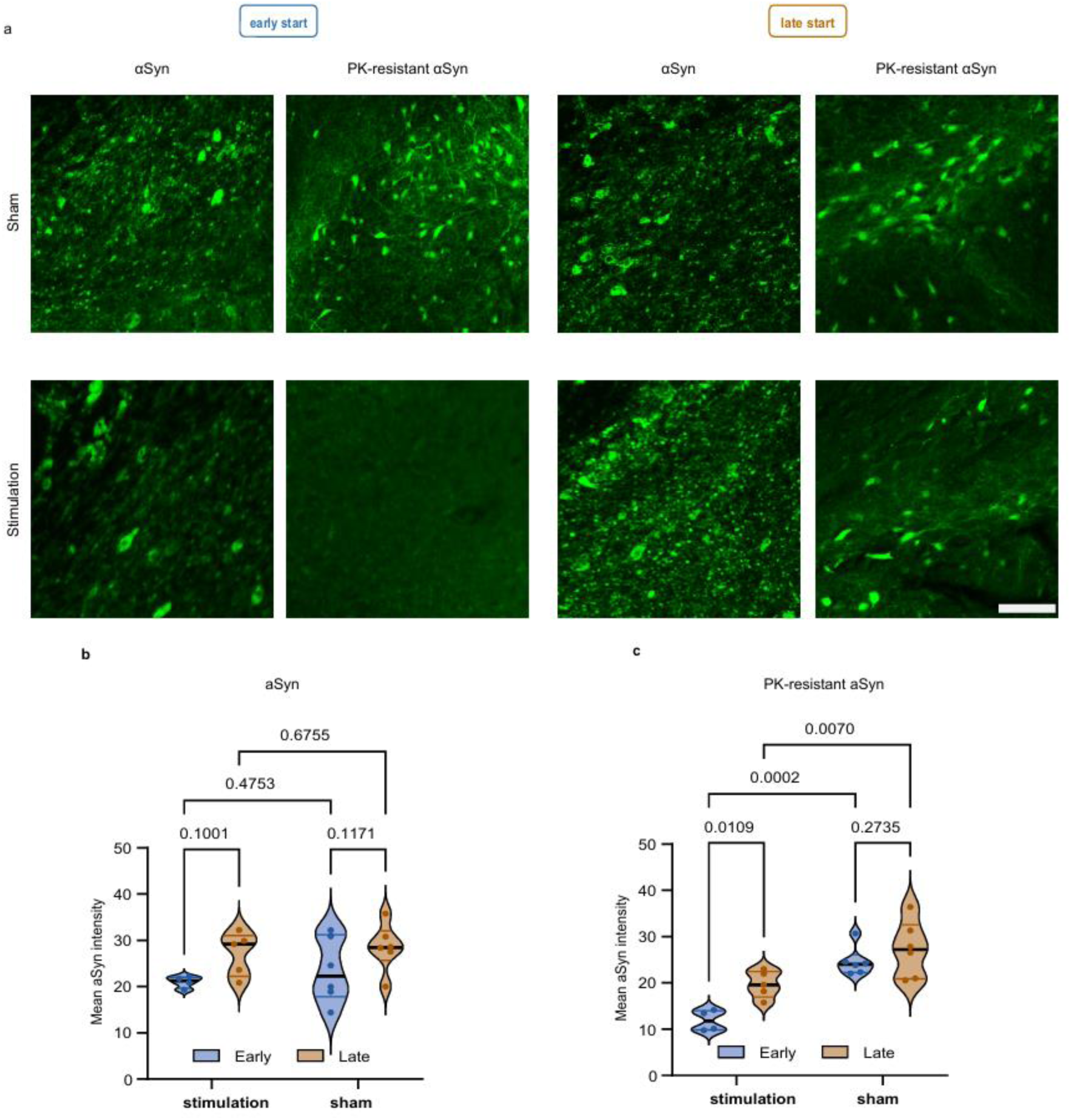
STN-DBS selectively reduces pathological α-synuclein aggregation. **a** Representative total and proteinase K (PK)-resistant α-synuclein immunofluorescence in stimulated and sham-stimulated A53T animals from the early– and late-start cohorts. **b**Quantification of total α-synuclein mean fluorescence intensity (MFI; stimulation: *F*(1,17) = 0.6787, *P* = 0.4214; timing: *F*(1,17) = 5.736, *P* = 0.0284; interaction: *F*(1,17) = 0.0581, *P* = 0.8125)., **c** Quantification of PK-resistant α-synuclein MFI (stimulation: *F*(1,17) = 31.58, *P* < 0.0001; timing: *F*(1,17) = 8.425, *P* = 0.0099; interaction: *F*(1,17) = 2.034, *P* = 0.1719). Statistical comparisons were performed using two-way ANOVA followed by uncorrected Fisher’s LSD multiple-comparisons tests. Each circle represents the mean value of one rat; n = 4-6 animals per group. Exact *P* values are indicated in the graphs. Data are presented as violin plots showing individual values, median and interquartile range. Scale bar = 200µm.

In contrast, STN-DBS reduced proteinase K-resistant α-synuclein in both treatment cohorts, with a more pronounced reduction following early stimulation. Early STN-DBS decreased the accumulation of proteinase K-resistant α-synuclein by approximately 50% relative to unstimulated A53T animals, whereas late stimulation produced a more modest, but still significant reduction (Fig. 5a,c). Thus, although stimulation at both disease stages reduced pathological α-synuclein accumulation, the effect was greater when stimulation started early. Together, these findings indicate that STN-DBS selectively reduces pathological, aggregation-prone α-synuclein species without affecting transgene expression, and that this effect is strongly dependent on the stage of disease at which stimulation is initiated.

### Early STN-DBS enhances autophagy-associated marker expression in SNpc dopaminergic neurons

Because clearance of aggregation-prone α-synuclein is thought to depend heavily on the autophagy-lysosomal pathway, we next investigated whether early STN-DBS engages this proteostatic system in surviving dopaminergic neurons. To test this, we quantified the cargo receptor p62/SQSTM1 and the autophagosome marker LC3B-components of the autophagy–lysosomal pathway, a central proteostatic system disrupted in PD^16^-in the SNpc (Fig. 6a). Regional SNpc analysis showed that early STN-DBS significantly increased the p62-positive area fraction compared with sham-treated A53T animals, whereas late stimulation did not detectably alter p62 immunoreactivity (Fig. 6b). Across animals, p62 area fraction positively correlated with the number of surviving TH^+^ neurons (Fig. 6c), linking enhanced autophagy-associated marker expression to preservation of dopaminergic neurons. Because neuroprotection was observed only with early STN-DBS, we restricted subsequent analyses within TH^+^ neuronal somata to the early-start cohort to explore potential cellular mechanisms associated with this protection. We quantified p62 and LC3B in A53T animals and included stimulated and sham-stimulated EV controls to determine whether the marker response also occurred within the vulnerable dopaminergic population in the absence of α-synuclein overexpression.

**Figure 6.**
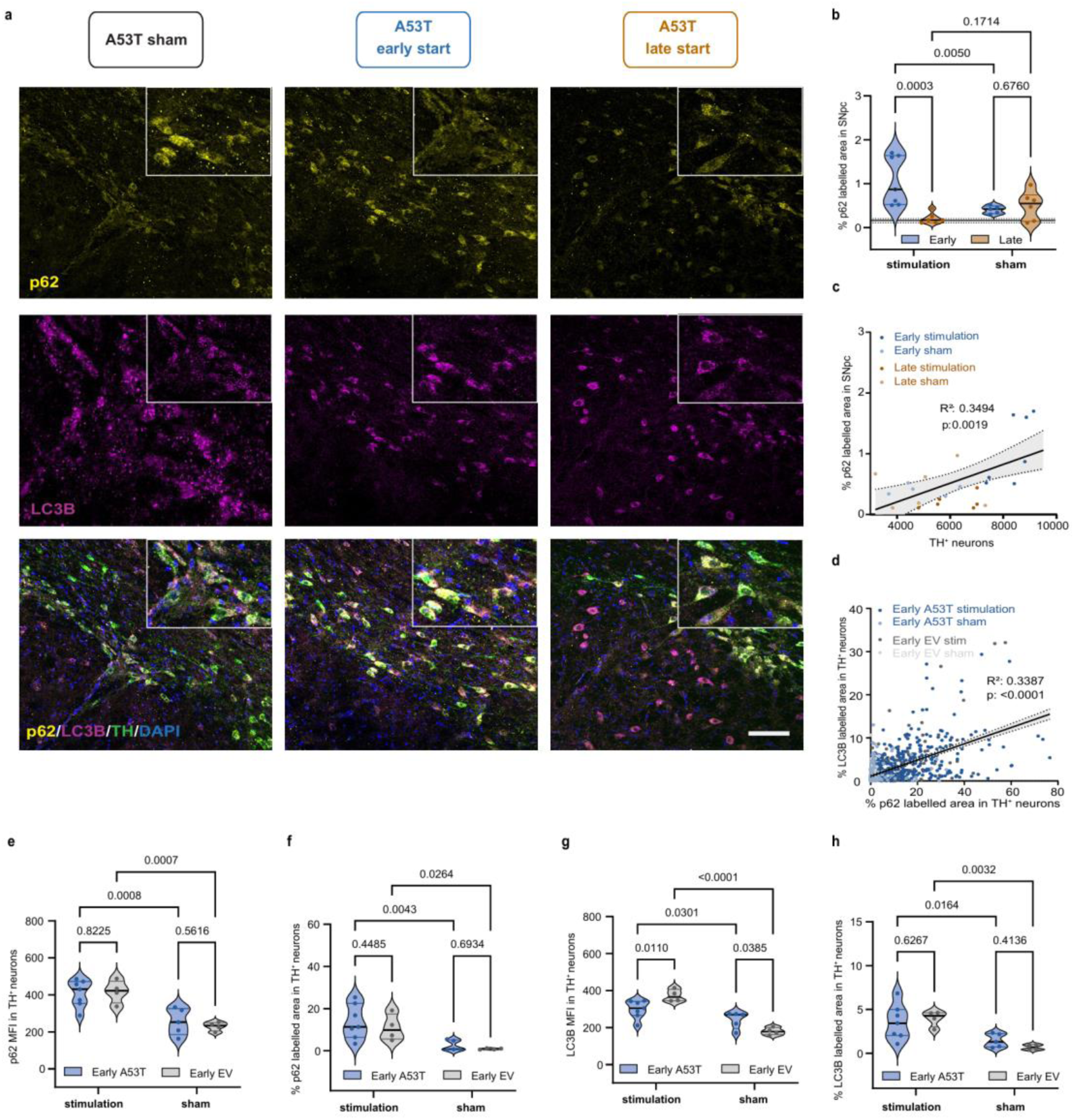
Early STN-DBS enhances autophagy-associated markers in SNpc dopaminergic neurons. **a** Representative confocal images of p62, LC3B, TH and DAPI immunofluorescence in the SNpc from sham, early– and late-start STN-DBS A53T animals; insets show higher-magnification views. Scale bar = 100µm. **b** Regional p62-positive area fraction in the SNpc across early– and late-start STN-DBS and sham groups. Two-way ANOVA followed by uncorrected Fisher’s LSD multiple-comparisons tests; stimulation: *F*(1,20) = 1.564, *P* = 0.2255; timing: *F*(1,20) = 6.854, *P* = 0.0165; interaction: *F*(1,20) = 10.52, *P* = 0.0041). Each circle represents the mean value of one rat; n = 5-7 animals per group. Exact *P* values are indicated in the graphs. The median and 95% confidence interval of the pooled EV sham groups are shown as reference (gray) and were not included in statistical comparisons. Data are presented as violin plots showing individual values, median and interquartile range. **c** Correlation between regional p62-positive area fraction and surviving TH^+^ neurons across all A53T cohorts combined (sham, early– and late-start STN-DBS). Each circle represents the mean values from one individual rat (n = 24). Simple linear regression: mean (solid black line) and error (dotted lines) indicated; *F(*1, 22) = 12.35, *R^2^* = 0.3494, *P* = 0.0019. **d** Correlation between LC3B– and p62-positive area fractions in TH^+^ neurons across all early STN-DBS cohorts combined (sham, EV and A53T). Each circle represents one TH^+^ neuron (n = 916). Simple linear regression: mean (solid black line) and error (dotted lines) indicated; *F(*1, 914) = 468.2, *R^2^* = 0.3387, *P* < 0.0001. **e, f** MFI (**e**) and labeled area fraction of p62 (**f**) within TH^+^ neurons in the early-start A53T and EV cohorts. **g, h** MFI (**g**) and labeled area fraction of LC3B (**h**) within TH^+^ neurons in the corresponding early-start A53T and EV cohorts. Two-way ANOVA followed by uncorrected Fisher’s LSD multiple-comparisons tests; **e**: stimulation: *F*(1,16) = 16.03, *P* = 0.010; condition: *F*(1,16) = 0.6785, *P* = 0.4222; interaction: *F*(1,16) = 0.0562, *P* = 0.8156; **f**: stimulation: *F*(1,16) = 33.84, *P* < 0.0001; condition: *F*(1,16) = 0.0770, *P* = 0.7849; interaction: *F*(1,16) = 0.3467, *P* = 0.5642; **g**: stimulation: *F*(1,16) = 44.17, *P* < 0.0001; condition: *F*(1,16) = 0.0984, *P* = 0.7578; interaction: *F*(1,16) = 13.03, *P* = 0.0024; **h**: stimulation: *F*(1,16) = 19.13, *P* = 0.0005; condition: *F*(1,16) = 0.0755, *P* = 0.7870; interaction: *F*(1,16) = 0.9063, *P* = 0.3553. Each circle represents the mean value of one rat; n = 4-7 animals per group. Exact *P* values are indicated in the graphs. Data are presented as violin plots showing individual values, median and interquartile range.

In the early-start A53T cohort, a direct comparison on STN-DBS to sham controls demonstrated increased p62 MFI and labeled area fraction in TH^+^ neurons (Fig. 6e, f), and likewise increased LC3B MFI and labeled area fraction (Fig. 6g, h). Similar stimulation-associated changes were observed in EV controls, indicating that modulation of neuronal activity can engage this proteostatic response even in the absence of α-synuclein overexpression (Fig. 6e-h). Of note, a significant positive correlation was observed between LC3B– and p62-positive area fractions within individual TH⁺ dopaminergic neurons (Fig. 6d). Together, these data indicate that early STN-DBS is associated with increased expression of autophagy-associated markers in SNpc dopaminergic neurons, coinciding with reduced α-synuclein aggregation and enhanced neuronal survival.

## Discussion

This study provides comprehensive preclinical evidence that STN-DBS exerts neuroprotective and disease-modifying effects in a progressive AAV1/2-A53T α-synuclein model of PD, but only when initiated prior to the establishment of stable motor dysfunction. Across behavioral, kinematic, neurochemical, and anatomical domains, the data converge on three principal conclusions.

First, the timing of DBS onset is decisive for neuroprotection. Both early and late stimulation produced comparable acute motor benefit during active stimulation, confirming robust symptomatic efficacy regardless of timing. However, only early DBS preserved nigral dopaminergic neurons, maintained striatal dopaminergic terminals, restored dopamine homeostasis, and markedly reduced α-synuclein pathology-approaching levels seen in uninjected controls. By contrast, late DBS failed to rescue the nigrostriatal substrate despite clear behavioral improvement during stimulation. This dissociation closely mirrors the clinical scenario in which DBS provides excellent motor benefit in advanced PD while the underlying neurodegeneration continues. Our findings suggest that, in a progressive synucleinopathy, the capacity for neuroprotection depends on the stage of disease at which intervention is initiated, with earlier stimulation preserving a greater fraction of the nigrostriatal system, while later intervention stabilizes rather than reverses established degeneration.

Second, the delayed-start design provides the critical logical step from symptomatic to disease-modifying interpretation. Early-start animals maintained superior outcomes across all domains after washout-including after a prolonged 29-day period during which both cohorts had received equivalent cumulative stimulation-arguing against differential stimulation exposure or residual acute effects as explanations. This durability satisfies criteria recently proposed for disease modification: a persistent ability to prevent, delay, halt, or reverse clinical progression on outcomes meaningful to patients and clinicians, maintained independently of the intervention’s ongoing presence and supported by biomarker evidence of altered pathophysiology^21^. Notably, current thinking generally classifies DBS among interventions that provide symptomatic control without altering neurodegeneration, a view based largely on clinical experience with stimulation initiated at advanced disease stages^21^-precisely the scenario recapitulated by our late-start cohort. Our findings suggest that this characterization may reflect the disease stage at which DBS is conventionally initiated in practice, rather than an intrinsic property of circuit-based neuromodulation, and argue for reconsidering the timing of DBS-rather than DBS per se-as the key determinant of its disease-modifying potential. This logic directly parallels delayed-start approaches used in clinical disease-modification trials and provides a rationale for applying analogous designs to neuromodulation strategies in human PD.

Third, the breadth of early DBS-mediated protection—spanning dopaminergic cell bodies, axonal terminals, neurochemical function, and protein pathology—suggests that circuit-level intervention can stabilize vulnerable systems upstream of irreversible degeneration. The congruence between durable behavioral rescue and preservation of structural and biochemical endpoints further supports a biologically meaningful effect rather than functional compensation alone.

One mechanistic framework that may help to interpret these timing-dependent effects is the concept of activity-dependent neurodegeneration in selectively vulnerable neurons. As outlined by Surmeier and colleagues^23,24,25^, SNpc dopaminergic neurons exhibit a distinctive physiological phenotype characterized by autonomous pacemaking, broad action potentials, low intrinsic calcium buffering and sustained Cav1-dependent calcium oscillations. This phenotype imposes continuous bioenergetic demand, promotes mitochondrial oxidant stress, and facilitates α-synuclein aggregation while limiting proteostatic reserve. In this setting, neurons operate close to bioenergetic and degradative limits, such that additional stressors can precipitate degeneration.

Within this framework, pathological network activity may act as a critical amplifier of vulnerability. Increased subthalamic nucleus activity in the parkinsonian state is expected to enhance glutamatergic drive to downstream targets, including SNc neurons, thereby augmenting calcium influx and mitochondrial workload. Early STN-DBS may attenuate this activity-dependent burden, potentially by acting at a stage when cellular compensatory mechanisms remain operative, reducing cumulative calcium loading and oxidant stress. Mechanistically, this antiglutamatergic effect of high-frequency STN-DBS may partly be explained by axonal conduction failure and synaptic transmission block at STN efferents, including the STN-SNc projection itself: in vitro recordings have shown that high-frequency stimulation of the STN rapidly and reversibly suppresses axonal fibre volleys and evoked excitatory postsynaptic currents at this synapse, effectively uncoupling the STN from its downstream targets for the duration of stimulation^26^. Consistent with this interpretation, early DBS in our study preserved striatal dopamine levels and normalized dopamine turnover, indicating maintenance of functional neurotransmission under reduced cellular stress. In parallel, the marked reduction in α-synuclein pathology, as assessed by immunohistochemical aggregate burden, suggests attenuation of the feed-forward interaction between calcium/oxidant stress and protein aggregation.

Our observations are backed by a recent study using a spiking neuron network-model of SNc-STN-GPe system to simulate metabolic vulnerability of SNc neurons and STN-mediated excitotoxicity for predicting the course of neurodegeneration^22^. In that model, STN-mediated excitotoxicity was sufficient to drive a self-reinforcing, runaway loss of SNc neurons once a critical threshold of cell loss was crossed, and simulated therapies such as glutamate inhibition, dopamine replacement therapy, or STN-DBS attenuated this process most effectively when applied before extensive degeneration had occurred, closely paralleling the timing-dependence of neuroprotection observed in our experimental model.

Beyond attenuation of glutamatergic excitotoxicity^12^, several additional, non-mutually exclusive mechanisms may contribute to this effect, including suppression of neuroinflammatory signaling^13^, upregulation of neurotrophic factors such as BDNF and GDNF^14^, and enhancement of autophagy-related clearance pathways^15^. The present dataset now provides direct support for involvement of autophagy-associated proteostatic pathways, while targeted studies will be required to define their causal contribution relative to other mechanisms.

The LC3B/p62 findings provide a plausible cellular link between early circuit intervention and reduced α-synuclein aggregation. Increased LC3B is compatible with enhanced autophagosome formation, whereas increased p62/SQSTM1 may reflect greater cargo recruitment to the autophagy–lysosomal pathway. The positive correlation between p62 and LC3B within TH-positive neurons, together with the association between p62 immunoreactivity and neuronal survival, suggests that early stimulation engages a coordinated proteostatic response in dopaminergic neurons. This interpretation is consistent with prior evidence that STN-DBS can activate autophagy or mitophagy through mTOR– and PP2A-related pathways^15,17^, and with reports that neuronal activity can promote TFEB-dependent lysosomal and autophagic programs^18^. TFEB-mediated autophagy is also neuroprotective in α-synuclein and oxidative-stress models of Parkinsonian neurodegeneration^19,20^. Importantly, LC3B and p62 are static markers and do not by themselves measure autophagic flux; however, the concomitant reduction in proteinase K–resistant α-synuclein and preservation of nigral neurons argue against a dominant impairment of lysosomal degradation and instead support enhanced aggregate handling as one candidate mechanism of early DBS-mediated neuroprotection.

A distinct question concerns why neuroprotective and behavioral advantage persist after stimulation withdrawal, given that total A53T α-synuclein expression-the initiating insult-remains unchanged. The LC3B and p62 findings suggest sustained proteostatic engagement as one possible mechanism, but cellular hysteresis offers a complementary and mechanistically parsimonious alternative. If pathological α-synuclein burden and impaired proteostatic capacity form a self-amplifying positive-feedback loop-where aggregate accumulation impairs lysosomal throughput and mitochondrial function, which in turn promotes further aggregation-early DBS may act by preventing the cell from crossing the threshold at which this loop becomes self-sustaining. When stimulation is withdrawn, the cell re-enters the disease trajectory from a substantially healthier starting point; the markedly lower PK-resistant α-synuclein burden even after washout is consistent with this interpretation. The 29-day washout demonstrates striking durability without establishing permanence: whether early-treated animals eventually recapitulate the full degeneration trajectory at a delayed or attenuated pace requires longer follow-up.

Critically, late DBS is not biologically inert: late stimulation still produced a significant, if more modest, reduction in PK-resistant α-synuclein compared with sham stimulation , indicating that late-stage neurons retain partial capacity to respond to circuit-level intervention. The early-versus-late distinction is therefore not a binary rescue-versus-null contrast but a gradient, where the magnitude of the protective response reflects the proportion of the potentially recoverable neuronal population remaining at the time of intervention. Whether the incomplete protection with late DBS reflects selective prior loss of the most vulnerable neurons, depletion of proteostatic reserve in persisting cells, or both remains to be determined.

Several limitations warrant consideration. Stimulation parameters were adapted from clinical practice and may not represent optimal settings for neuroprotection. Although the convergence of structural, neurochemical, pathological, and autophagy-associated findings supports a biological effect, the precise cellular mechanisms remain to be established. In particular, LC3B and p62 were measured at a single terminal time point and do not directly quantify autophagic flux; future work should include lysosomal markers such as LAMP1/2, cathepsin D and TFEB, as well as pharmacological or genetic tests of whether autophagy is required for DBS-mediated neuroprotection.

A key translational consideration is that the early-versus-late dichotomy in this model maps onto a more fundamental variable: whether stimulation is initiated while nigrostriatal neurons remain on the recoverable side of a cellular commitment threshold. The AAV1/2-A53T model generates a spatially targeted and temporally compressed insult; by five weeks post-injection, a substantial proportion of vulnerable neurons may have already crossed an irreversible commitment point or undergone cell death. This synchronicity of degeneration differs fundamentally from human PD, where neuronal vulnerability is heterogeneous and cell loss unfolds asynchronously over years to decades. At any given clinical disease stage in humans, the substantia nigra likely harbours a distribution of neuronal states—cells already lost, cells irreversibly committed, and cells that remain potentially recoverable—such that the absence of neuroprotection in the late-start cohort does not exclude meaningful rescue of a recoverable fraction at later clinical stages.

Available clinical data constrain the estimate of how far back the therapeutic window might extend. Neuropathological studies estimate that approximately 50% of neurons in the lateral ventral substantia nigra are already lost at the time of first motor symptoms^28^, and dopaminergic terminal binding assessed by DAT SPECT is reduced by over 45% relative to healthy controls even near diagnosis^29^. Even in the EARLYstim trial—the most ambitious large DBS study to date—mean disease duration at surgery was 7.3 years^27^. Young-onset patients (motor onset before 50 years) represent a particularly relevant target population: they face the longest disease trajectory, develop motor fluctuations and dyskinesias early in the levodopa treatment course^30^, and levodopa itself has not demonstrated disease-modifying effects in randomised delayed-start trials^31^. Assessing residual nigrostriatal integrity at the time of DBS implantation—through DAT imaging or biomarker staging—is therefore an important prerequisite for translating the present findings to clinical trial design.

In summary, early STN-DBS—initiated prior to the onset of stable motor impairment—preserves nigrostriatal integrity, restores dopamine homeostasis, reduces α-synuclein pathology, and produces sustained functional benefit consistent with disease modification in the A53T-rat model. These findings provide mechanistic and conceptual support for reconceptualizing DBS as a potential disease-modifying intervention when applied within a critical temporal window, and motivate a prospective clinical trial employing the delayed-start design in biologically defined early-stage PD populations, potentially even as a disease-modifying alternative to dopamine replacement therapy.

## Methods

### Animals

Eighty-two adult male Sprague-Dawley rats were obtained from Charles River Laboratories (Sulzfeld, Germany) and maintained under standard conditions (12-hour light/dark cycle, 21°C, unrestricted food and water). Seventy-two rats were included in final analyses; three were excluded due to inadequate baseline reaching performance. Male rats were used exclusively to eliminate potential hormonal influences on behavioral testing and neurodegeneration analysis. All procedures were approved by the Government of Lower Franconia, Würzburg (License No. RUF 55.2.2-2532.2-767) in compliance with EU Directive 2010/63/EU.

### AAV1/2-A53T α-synuclein injection and PD model induction

Rats weighing approximately 280 g received unilateral stereotactic injection of 2 µl AAV1/2 encoding human mutant A53T α-synuclein (2.55 × 10^12^ genomic particles/ml; Genedetect, Basel, Switzerland) or empty vector into the right substantia nigra. Coordinates (from bregma, Paxinos & Watson atlas): AP −5.2 mm, ML ±2.0 mm, DV −7.4 mm. Surgical procedures followed previously published protocols (Koprich et al., 2010; Musacchio et al., 2017).

### STN-DBS electrode implantation and stimulation delivery

All animals underwent ipsilateral microelectrode-guided implantation of monopolar platinum/iridium DBS electrodes (UE-PSEGSECN1M; FHC Inc., Bowdoin, ME) into the STN (AP −3.6 mm, ML ±2.5 mm, DV −7.7 mm) as previously described (Musacchio et al., 2017). A custom-made connector (GT-Labortechnik, Arnstein, Germany) was secured to the skull with dental cement. High-frequency stimulation (HFS) was delivered via a multichannel stimulus generator (Type STG 4004; Multichannel Systems, Reutlingen, Germany) at 130 Hz, 60 µs pulse width, with amplitude set 20% below the threshold for stimulation-induced motor side effects. All implanted animals not designated as stim-ON served as sham controls (electrode present, no stimulation).

### Experimental groups and design

| **Experiment** | **Group** | **n** | **Description** |
|---|---|---|---|
| Late DBS | EV stim-OFF | n = 7 | AAV empty vector; electrode; no stimulation |
| Late DBS | EV stim-ON | n = 7 | AAV empty vector; electrode; 21 days HFS from week 5 |
| Late DBS | A53T stim-OFF | n = 8 | AAV-A53T; electrode; no stimulation |
| Late DBS | A53T stim-ON | n = 8 | AAV-A53T; electrode; 21 days HFS from week 5 (after deficit) |
| Early DBS | EV stim-OFF | n = 5 | AAV empty vector; electrode; no stimulation |
| Early DBS | EV stim-ON | n = 5 | AAV empty vector; electrode; 21 days HFS from day 7 |
| Early DBS | A53T stim-OFF | n = 6 | AAV-A53T; electrode; no stimulation |
| Early DBS | A53T stim-ON | n = 6 | AAV-A53T; electrode; 21 days HFS from day 7 (before deficit) |

### Behavioral testing: Single pellet reaching task (SPRT)

Following a one-week acclimation and 19 days of pre-injection training, dominant forelimb preference was established and motor performance was assessed. Each session: 20 attempts, scored as 1 (successful pellet retrieval), 0.5 (pellet grasped then dropped), or 0 (failed attempt). Values expressed as percentage of pre-injection baseline. Testing time points: baseline, post-injection (day 7 for early; week 5 for late), end of stimulation, 24-hour washout, and 29-day washout (early only). Three animals were excluded for insufficient baseline performance or training effect.

### DeepLabCut-based kinematic analysis

Reaching trajectories were tracked using DeepLabCut (ResNet-50; 550,000 training iterations; training set error 4.01 pixels; test set error 10.12 pixels; 640 × 480 video). Seventeen body parts, five chamber structures, and the pellet were annotated. Likelihood threshold: p-cutoff 0.6. Horizontal endpoint distance from forepaw midpoint to pellet position was computed per trial. First 10 qualified trials per session were included. Kinematic analyses used custom MATLAB scripts (v2019b) with trajectory normalization, heatmap visualization, and endpoint clustering.

### Tissue preparation

Rats were transcardially perfused with 0.1 M phosphate-buffered saline (PBS) + heparin, followed by 4% paraformaldehyde (PFA) in PBS. Brains were collected and sectioned coronally at the level of −0.26 mm relative to bregma. Ventral striatal tissue intended for high-performance liquid chromatography (HPLC) analysis was snap-frozen in isopentane. The remaining dorsal portions were post-fixed for 2 days and cryoprotected in 30% sucrose in PBS for 4 days before coronal sectioning at 40 µm. Sections were collected in six-series for the subthalamic nucleus (STN) and substantia nigra (SN), and in twelve-series for the dorsal striatum at the following coordinates relative to bregma: −0.8, −3.12 to −4.20 and −4.36 to −6.72 mm.High-performance liquid chromatography Striatal tissue was homogenized and centrifuged at 10,000 × g for 20 min. Dopamine (DA) and homovanillic acid (HVA) were quantified in the resulting supernatant using high-performance liquid chromatography (HPLC), following the protocol described by Koprich et al. (2011). Analyte content was normalized to total protein and expressed as ng per mg protein. The HVA/DA ratio was calculated as an index of dopamine turnover.

### TH/Nissl staining and stereological analysis

TH/Nissl staining was performed as previously described. Briefly, free-floating sections were incubated with rabbit anti-tyrosine hydroxylase (TH; 1:1,000; Abcam, #ab112), followed by a biotinylated goat anti-rabbit secondary antibody (1:100; Vector Laboratories, #BA-1000), avidin–biotin complex (ABC; Thermo Fisher Scientific, #32050) amplification and visualized with diaminobenzidine (DAB; Vector Laboratories, #SK-4100). For Nissl counterstaining, sections were incubated in cresyl violet solution (1g of cresyl violet + 10ml of 100% acetic acid ad 1l of distilled water) for 30 minutes at RT. After washing in distilled water, sections were dehydrated in an ascending of ethanol series (70%, 96%, and 100%) and incubated in xylene solution.

Optical fractionator stereology was performed using Stereo Investigator v11.07 (MBF Biosciences). Counting parameters: grid size 130 × 130 µm, counting frame 60 × 60 µm, guard zone 1.5 µm. Sections were viewed under a 100×/1.25 numerical aperture objective (Olympus) on a BX53 microscope. Gundersen coefficients of error for m = 1 were ≤ 0.09 for all sections counted. TH⁺ and Nissl⁺ neurons were quantified in SNpc (1/6 section series).

Optical density (OD) of striatal dopaminergic TH^+^ fibers was analyzed on DAB-stained sections using ImageJ (NIH). Brightfield images using identical settings were transformed into 8-bit greyscale images and the relative OD was calculated by dividing the injected by the uninjected side after background subtraction from the non-specifically stained corpus callosum.

### α-synuclein staining and proteinase K treatment

For detection of total α-synuclein, free-floating brain sections were washed three times for 5 min in 1× PBS and blocked for 1 h at room temperature in PBS containing 2% bovine serum albumin (BSA) and 10% normal goat serum (NGS). Sections were incubated overnight at 4 °C with rabbit anti-α-synuclein (1:10,000; Sigma-Aldrich, #S3062) and chicken anti-TH (1:500; Abcam, #ab76442), diluted in PBS containing 2% BSA and 2% NGS. After three washes in PBS, sections were incubated for 2 h at room temperature with goat anti-rabbit Cy3 (1:300; Dianova, #111-165-144) and goat anti-chicken Alexa Fluor 488 (1:300; Invitrogen, #A11039), diluted in PBS containing 2% BSA and 2% NGS. Sections were subsequently washed three times in PBS and mounted using Fluoromount-G containing DAPI (Sigma, #D8417). To assess aggregated, proteinase K (PK)-resistant α-synuclein, adjacent 40-µm sections were subjected to PK (Sigma-Aldrich, #P2308) digestion before immunostaining. This digestion step preferentially removes PK-sensitive α-synuclein, thereby enriching the detection of PK-resistant α-synuclein species associated with aggregated α-synuclein. Sections were washed twice in 1× PBS and incubated in pre-warmed 1× PBS at 50 °C for 30 min before incubation with the PK solution at 50 °C for 30 min. Following PK digestion, sections were processed using the same immunofluorescence staining procedure described above.

Images were acquired using identical microscope settings across all experimental groups. Quantification of α-synuclein immunoreactivity was performed in defined regions of interest within the substantia nigra and striatum using ImageJ (NIH). Optical density or fluorescence intensity was measured after background subtraction and normalized to the contralateral hemisphere or control group as appropriate.

### Immunofluorescence staining and quantification of LC3B/p62 autophagy-associated markers

To assess the autophagy–lysosomal pathway, free-floating brain sections were washed in 1× PBS and incubated for 30 min at room temperature in 100 mM glycine (pH 7.4). Sections were blocked for 1 h at room temperature in 5% BSA, 5% normal donkey serum (NDS), and 0.3% Triton X-100 in PBS. Sections were incubated overnight at 4 °C with rabbit anti-LC3B (1:500; Sigma-Aldrich, #L7543), guinea pig anti-p62/SQSTM1 (1:500; Progen, #GP62-C), and chicken anti-TH (1:500; Abcam, #ab76442) diluted in 1% BSA, 1% NDS, and 0.3% Triton X-100 in PBS. After three washes in PBS, sections were incubated for 2 h at room temperature with donkey anti-rabbit Cy3, donkey anti-chicken Alexa Fluor 488, and donkey anti-guinea pig Cy5 secondary antibodies (all 1:300; Jackson ImmunoResearch; #711-165-152, #703-545-155, and #706-175-148, respectively) diluted in 1% BSA, 1% NDS, and 0.3% Triton X-100 in PBS. Sections were washed three times with PBS and mounted with Fluoromount-G containing DAPI (Sigma, #D8417).

Image analysis was performed in Fiji/ImageJ. Maximum-intensity projections were generated from z-stack images before analysis. LC3B and p62 channels were background-subtracted and a constant threshold was applied across all images. Identical image acquisition and analysis parameters were used for all samples. Two coronal sections per animal were analyzed, with the SNpc defined as the regional ROI. In addition, individual TH-positive neuronal somata within the SNpc were manually outlined. For both regional and neuronal ROIs, LC3B and p62 area fraction and mean fluorescence intensity were quantified.

### Statistical analysis and reproducibility

All behavioral, kinematic, histological, imaging and biochemical analyses were performed by trained investigators. Outcome assessors were blinded to genotype and treatment allocation whenever group identity could be concealed. Animals were randomly placed into stimulation or sham groups using a random generator (http://www.randomizer.org). For biometrical sample size estimation, G*Power (v.3.1.3) was used. Calculation of appropriate sample size groups was performed using a priori power analyses with a defined adequate power of 0.8 (1 − β error) and an α error of 0.05. To determine the prespecified effect size d or f, previously published data were considered as comparable reference values. The number of individual rats per group (number of biologically independent samples) for each experiment and the meaning of each data point are indicated in the respective figure legends. Statistical analyses were performed in GraphPad Prism v10.2.1 (GraphPad Software). Data distribution and normality was assessed by Q-Q plots and using the Shapiro-Wilk test. Comparisons of two groups were performed with a paired Student’s t test, multiple comparisons using two-way analysis of variance (ANOVA), with stimulation (stim-ON, stim-OFF) and timing (Early DBS, Late DBS) or condition (EV, A53T) as factors and their interaction included in the model, followed by uncorrected Fisher’s least significant difference (LSD) tests. Statistical significance was defined as *P* < 0.05. Exact *P* values are provided in the figures and figure legends. Data are presented as violin plots showing the distribution of individual values, with the median and interquartile range indicated. Where indicated, the median and 95% confidence interval of the pooled EV-sham groups are overlaid as a reference; these groups were not included in the statistical comparisons with A53T groups.

## Author Information & Data Availability

### Author Contributions

Chi-Wang Ip: Conceptualization, Methodology, Writing – Review & Editing, Supervision, Funding Acquisition.

Syeda Madiha: Investigation and Formal Analysis, Writing – Review & Editing,

Katarina Hofmann: Investigation and Formal Analysis, Writing – Review & Editing,

Dennis Klein: Investigation and Formal Analysis (autophagy-marker experiments and analysis), Writing – Review & Editing

Wei Chen: Investigation and Formal Analysis (α-synuclein aggregation), Methodology, Writing – Review & Editing.

Rhonda McFleder: Investigation and Formal Analysis, Writing – Review & Editing,

Susanne Knorr: Investigation and Formal Analysis (HPLC), Writing – Review & Editing

James Koprich: Methodology, Writing – Review & Editing

Jonathan Brotchie: Methodology, Writing – Review & Editing

Jens Volkmann: Conceptualization, Methodology, Writing – Original Draft, Review & Editing, Supervision, Funding Acquisition.

### Ethics Statement

All animal experiments were conducted under approval of the Government of Lower Franconia, Würzburg, Germany (License No. RUF 55.2.2-2532.2-767), in full compliance with EU Directive 2010/63/EU.

### Data Availability

All raw behavioral data, stereological counts, catecholamine HPLC values, α-synuclein quantification, and LC3B/p62 autophagy-marker analyses are available from the corresponding author upon reasonable request. DeepLabCut model weights and MATLAB kinematic analysis scripts are available at [GitHub URL].

## Acknowledgements

This study was supported by the Deutsche Forschungsgemeinschaft (DFG, German Research Foundation; Project-ID 424778381, TRR 295, project A1).

Chat GPT 6 Astra (OpenAI), Claude Opus 4.8 and Claude Fable 5 (Anthropic) were used during manuscript preparation and revision for editorial and design assistance, including spelling and grammar correction, stylistic revision of author-drafted text, and quality control. The tool was not used to generate or analyse data or formulate scientific claims. All analyses, interpretations, and conclusions are the authors’ own and were verified by them.

