## Extended data for "Timing determines whether subthalamic stimulation is disease-modifying in a synucleinopathy rat model of Parkinson’s disease"

### Extended Data Fig. 2 | Early and late STN-DBS improves motor performance

**a - c** Single-pellet reaching task (SPRT) success rate in late-start A53T and EV groups at 5 weeks post AAV-injection (**a**), after 21 days of STN-DBS (**b**) and after 24 hours of washout in late-start A53T STN-DBS rats (**c**). **d - g** SPRT success rate in early-start A53T and EV groups at 7 days post AAV-injection (**d**), after 21 days of STN-DBS (**e**), after 24 hours of washout in early-start A53T STN-DBS rats (**f**), and after 29 days of washout in early-start A53T and EV groups (**g**). Statistical comparisons were performed using two-way ANOVA followed by uncorrected Fisher’s LSD multiple-comparisons tests (**a**, **b, d, e, g**) and paired Student’s *t* test (**c, f**). **a**: stimulation: $F(1,26) = 0.0002$, $P = 0.9898$; condition: $F(1,26) = 301.5$, $P < 0.0001$; interaction: $F(1,26) = 0.0859$, $P = 0.7718$; **b**: stimulation: $F(1,26) = 16.03$, $P = 0.0005$; condition: $F(1,26) = 127.3$, $P < 0.0001$; interaction: $F(1,26) = 15.05$, $P = 0.006$; **c**: paired two-sided Student’s *t*-test: $t = 1.609$, $df = 7$; **d**: stimulation: $F(1,18) = 0.0062$, $P = 0.9379$; condition: $F(1,18) = 0.0190$, $P = 0.0892$; interaction: $F(1,18) = 0.0249$, $P = 0.8763$; **e**: stimulation: $F(1,18) = 17.46$, $P = 0.0006$; condition: $F(1,18) = 25.77$, $P < 0.0001$; interaction: $F(1,18) = 17.59$, $P = 0.0005$; **f**: paired two-sided Student’s *t*-test: $t = 1.297$, $df = 5$); **g**: stimulation: $F(1,18) = 24.86$, $P < 0.0001$; condition: $F(1,18) = 26.11$, $P < 0.0001$; interaction: $F(1,18) = 14.75$, $P = 0.0012$. Each circle represents the mean value of one rat; $n = 5$-8 animals per group. Exact $P$ values are indicated in the graphs. Data are presented as violin plots showing individual values, median and interquartile range.

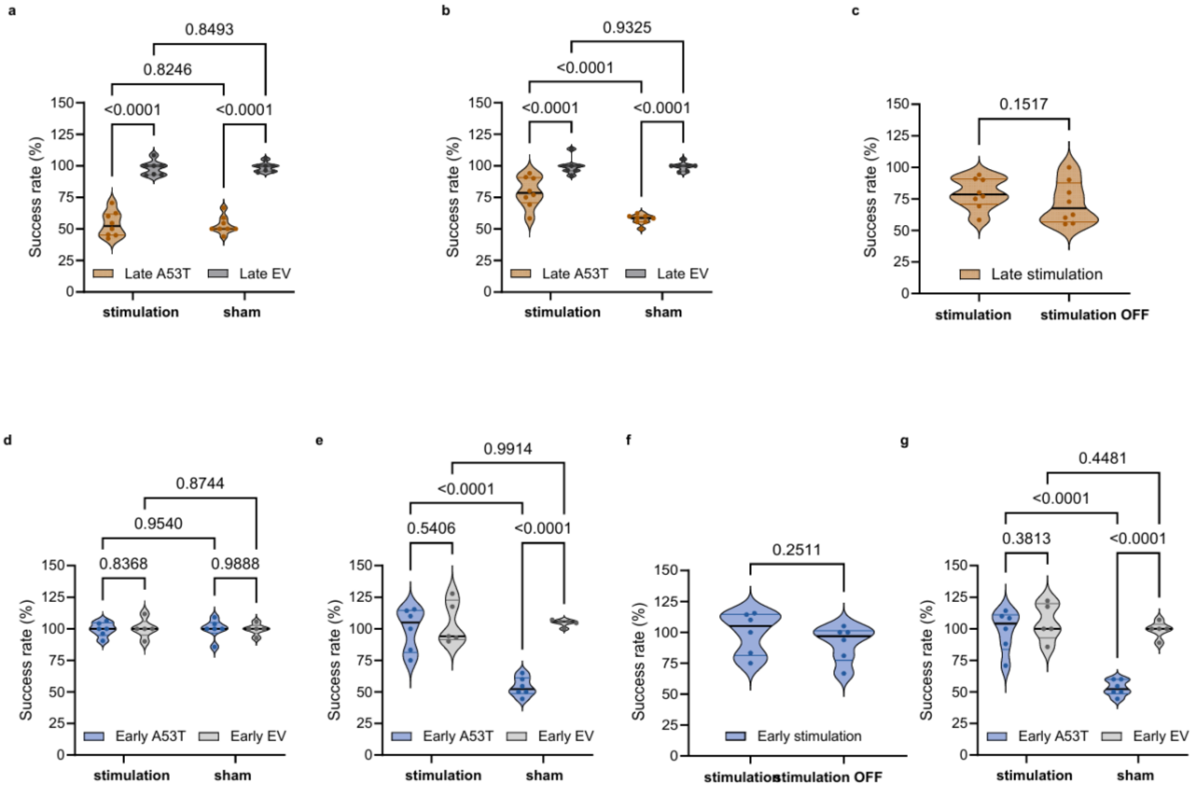

a
0.8493
0.8246
<0.0001
<0.0001
Success rate (%)
150
125
100
75
50
25
0
Late A53T
Late EV
stimulation
sham
b
0.9325
<0.0001
<0.0001
<0.0001
Success rate (%)
150
125
100
75
50
25
0
Late A53T
Late EV
stimulation
sham
c
0.1517
Success rate (%)
150
125
100
75
50
25
0
Late stimulation
stimulation
stimulation OFF
d
0.8744
0.9540
0.8368
0.9888
Success rate (%)
150
125
100
75
50
25
0
Early A53T
Early EV
stimulation
sham
e
0.9914
<0.0001
0.5406
<0.0001
Success rate (%)
150
125
100
75
50
25
0
Early A53T
Early EV
stimulation
sham
f
0.2511
Success rate (%)
150
125
100
75
50
25
0
Early stimulation
stimulation
stimulation OFF
g
0.4481
<0.0001
0.3813
<0.0001
Success rate (%)
150
125
100
75
50
25
0
Early A53T
Early EV
stimulation
sham

### Extended Data Fig. 3 | Early and late STN-DBS improves reaching kinematics

**a - d** Horizontal endpoint distance from the forepaw to the pellet in late-start A53T and EV groups at baseline (**a**), 5 weeks post AAV-injection (**b**), after 21 days of STN-DBS (**c**) and after 24 hours of washout in late-start A53T STN-DBS rats (**d**). **e - i** Horizontal endpoint distance from the forepaw to the pellet in early-start A53T and EV groups at baseline (**e**), 7 days post AAV-injection (**f**), after 21 days of STN-DBS (**g**), after 24 hours of washout in early-start A53T STN-DBS rats (**h**), and after 29 days of washout in early-start A53T and EV groups (**i**). Statistical comparisons were performed using two-way ANOVA followed by uncorrected Fisher’s LSD multiple-comparisons tests (**a - c, e – g, i**) and paired Student’s $t$ test (**d, h**). **a**: stimulation: $F(1,25) = 0.0056$, $P = 0.9408$; condition: $F(1,25) = 0.0229$, $P = 0.8807$; interaction: $F(1,25) = 0.0342$, $P = 0.8548$; **b**: stimulation: $F(1,25) = 0.0099$, $P = 0.9216$; condition: $F(1,25) = 17.40$, $P = 0.0003$; interaction: $F(1,25) < 0.0001$, $P = 0.9979$; **c**: stimulation: $F(1,25) = 5.010$, $P = 0.0344$; condition: $F(1,25) = 13.29$, $P = 0.0012$; interaction: $F(1,25) = 3.931$, $P = 0.0585$; **d**: paired two-sided Student’s $t$-test: $t = 0.4340$, $df = 7$; **e**: stimulation: $F(1,18) = 0.0017$, $P = 0.9671$; condition: $F(1,18) = 0.0006$, $P = 0.9813$; interaction: $F(1,18) = 0.0076$, $P = 0.9314$; **f**: stimulation: $F(1,18) = 0.0224$, $P = 0.8828$; condition: $F(1,18) = 0.1598$, $P = 0.6941$; interaction: $F(1,18) = 0.0009$, $P = 0.9762$; **g**: stimulation: $F(1,18) = 11.19$, $P = 0.0036$; condition: $F(1,18) = 14.10$, $P = 0.0014$; interaction: $F(1,18) = 9.128$, $P = 0.0073$; **h**: paired two-sided Student’s $t$-test: $t = 0.1493$, $df = 5$; **i**: stimulation: $F(1,18) = 24.54$, $P = 0.0001$; condition: $F(1,18) = 29.65$, $P < 0.0001$; interaction: $F(1,18) = 22.61$, $P = 0.0002$. Each circle represents the mean value of one rat; n = 5-8 animals per group. Exact $P$ values are indicated in the graphs. Data are presented as violin plots showing individual values, median and interquartile range.

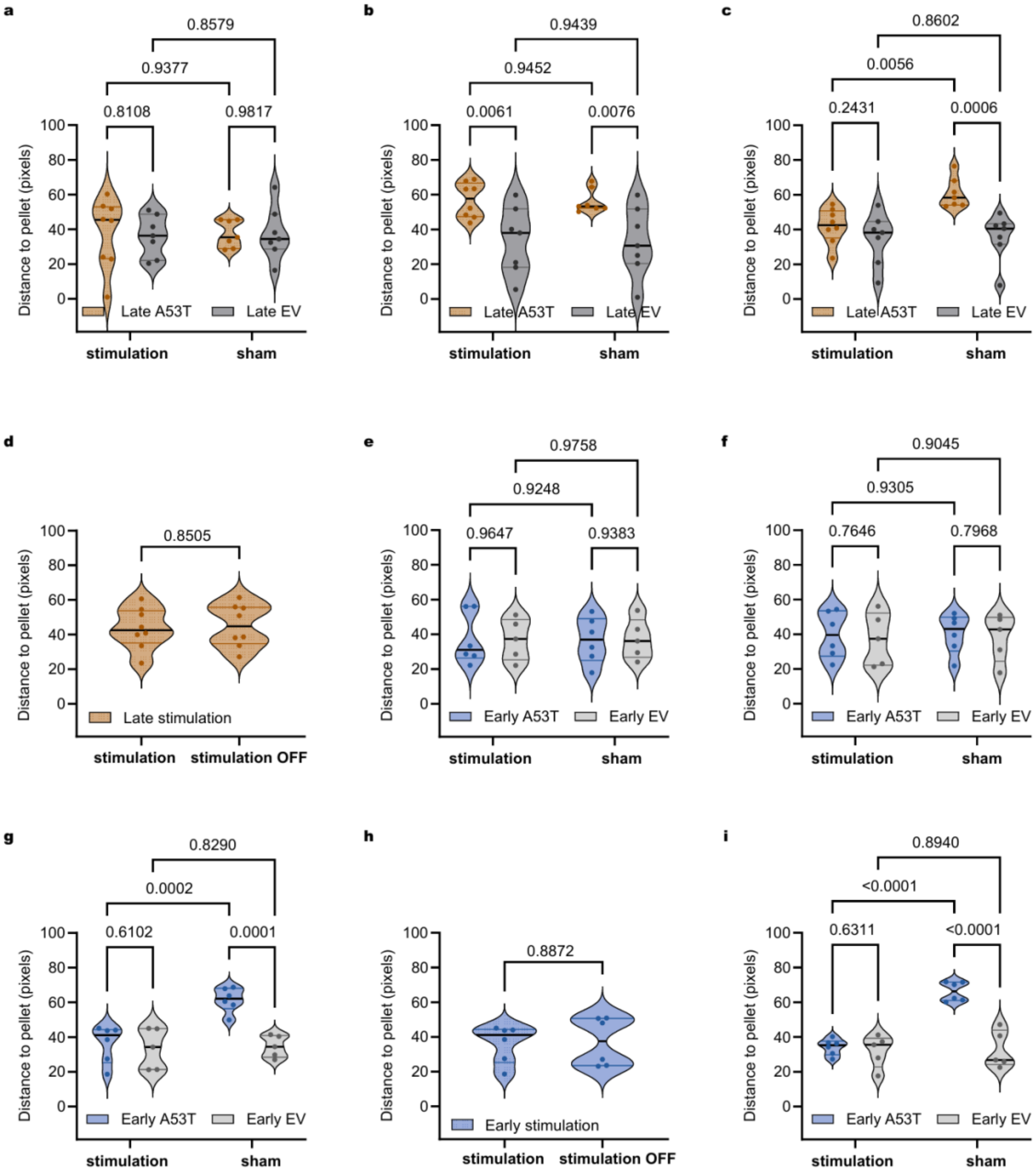

a
0.8579
0.9377
0.8108
0.9817
Distance to pellet (pixels)
100
80
60
40
20
0
Late A53T
Late EV
stimulation
sham

b
0.9439
0.9452
0.0061
0.0076
Distance to pellet (pixels)
100
80
60
40
20
0
Late A53T
Late EV
stimulation
sham

c
0.8602
0.0056
0.2431
0.0006
Distance to pellet (pixels)
100
80
60
40
20
0
Late A53T
Late EV
stimulation
sham

d
0.8505
Distance to pellet (pixels)
100
80
60
40
20
0
Late stimulation
stimulation
stimulation OFF

e
0.9758
0.9248
0.9647
0.9383
Distance to pellet (pixels)
100
80
60
40
20
0
Early A53T
Early EV
stimulation
sham

f
0.9045
0.9305
0.7646
0.7968
Distance to pellet (pixels)
100
80
60
40
20
0
Early A53T
Early EV
stimulation
sham

g
0.8290
0.0002
0.6102
0.0001
Distance to pellet (pixels)
100
80
60
40
20
0
Early A53T
Early EV
stimulation
sham

h
0.8872
Distance to pellet (pixels)
100
80
60
40
20
0
Early stimulation
stimulation
stimulation OFF

i
0.8940
<0.0001
0.6311
<0.0001
Distance to pellet (pixels)
100
80
60
40
20
0
Early A53T
Early EV
stimulation
sham
